# MaizeSiteTrace V3.3 for transcript-level prioritization of microRNA target sites in maize

**DOI:** 10.64898/2026.12.03.771111

**Authors:** Luigi Cocozza

## Abstract

**Background:** Plant microRNA target assessment draws on sequence complementarity, expression and transcript cleavage. A match at the gene level may represent different sites on the same transcript. MaizeSiteTrace V3.3 retains candidate intervals and their transcript and gene identifiers so that researchers can examine the evidence for each site. The platform also implements an experimental graph autoencoder for reconstructing similarity links between small RNAs.

**Results:** In a focused reanalysis of public Zhengdan958 maize seedling-root data, three mature microRNAs were screened against 72,539 B73 NAM 5.0 transcripts. MaizeSiteTrace reported 41 sites associated with 15 distinct genes. TargetFinder v1.7 reported 43 microRNA–gene pairs from the same sequence inputs. The predictors shared 11 of the 15 MaizeSiteTrace pairs (73.3%), with a Jaccard index of 23.4%. Four microRNA–gene pairs were reported only by MaizeSiteTrace under the tested settings; two zma-miR408a pairs showed significant gene downregulation alongside a descriptive increase in the microRNA. Seven candidate genes showed lower abundance under drought at an adjusted P value below 0.05, alongside descriptive increases in their corresponding microRNAs. Public degradome records supported two predicted microRNA–gene pairs at different intervals on the corresponding transcript isoforms. In a separate transductive benchmark, the graph autoencoder achieved a test area under the receiver operating characteristic curve of 0.542509 and an average precision of 0.554925 for reconstruction of graph similarity links. In additional screens using the unchanged V3.3 release, 79 Seeve microRNAs produced 410 candidate sites in 189 genes; four Zhengdan958 small RNAs yielded 22 sites across 10 genes. Exploratory top-20 gene rankings evaluated in independent transcriptomic datasets did not show a consistent advantage after adding MaizeSiteTrace site features.

**Conclusions:** For each candidate target site, MaizeSiteTrace reports the transcript isoform and the coordinates of the predicted interval, allowing comparison with experimental evidence. In the maize case study, public degradome data documented cleavage on the corresponding transcript isoform for two microRNA–gene pairs, outside the predicted interval in both cases. The graph autoencoder benchmark evaluates the reconstruction of similarity links between small RNAs.

## Background

Plant microRNA target prediction uses sequence complementarity to nominate transcripts for further study. Tools such as TargetFinder and psRNATarget score candidate alignments using different rules [1, 2, 3]. Degradome methods instead detect RNA ends associated with cleavage and report evidence at specific positions [4]. Pairing these results with condition-level expression data introduces a further unit of analysis, the gene, commonly represented by an aggregate across transcripts. Candidate review therefore requires explicit identifiers and coordinates at each stage.

A shortlist that contains only gene identifiers can obscure differences among isoforms or among multiple candidate sites on one isoform. MaizeSiteTrace V3.3 was developed to preserve the link between the screened small RNA, the transcript interval and the parent gene throughout reporting. The intended use is an exploratory screen with auditable outputs. We illustrate the approach using a focused reanalysis of a published study of drought-treated Zhengdan958 maize seedling roots [5].

## Implementation

### Platform engineering and data flow

The Windows x64 distribution runs two Linux container services through Docker Compose [6]. The main service exposes a Streamlit interface at localhost port 8503 and a FastAPI service at localhost port 8000. The main interface presents exploratory rankings and graph outputs and includes a graph autoencoder (GAE) training page. The page launches training through a subprocess [7]. The benchmark described in this article uses a separate training procedure [8].

The Target Prediction V3.3 service exposes a second Streamlit interface at localhost port 8502. The application passes uploaded inputs and run parameters to a Python screening engine. The deployment mounts the reference and project directories read-only and writes run artifacts to a dedicated host-mounted directory. The sequence-screening engine generated the target intervals evaluated in the drought case study. TargetFinder, expression analysis and the public degradome audit were run downstream. The graph autoencoder was evaluated on the separate task of reconstructing similarity links between small RNAs.

The sequence screen takes small RNA sequences in FASTA format, a reference transcriptome in FASTA format and a transcript-to-gene mapping table. Optional expression matrices and sample metadata allow the interface to annotate candidate pairs with expression direction by genotype. The quality-control stage checks the RNA alphabet, sequence length from 18 to 30 nucleotides and a configurable minimum sequence entropy. Users can set the mismatch ceiling and the maximum number of reported sites per RNA.

### Candidate enumeration and ranking

For each eligible small RNA, the engine reverse-complements the sequence and indexes up to three exact 8-nucleotide anchors drawn from its beginning, middle and end. The engine scans transcripts with an available gene mapping. An anchor match nominates the corresponding start coordinate, and a per-transcript set prevents repeated examination of the same RNA and start position. Full-length, ungapped comparisons are evaluated with an unweighted mismatch count. For an RNA of length L with m mismatches, the reported identity fraction is (L − m) / L. Transcript intervals are one-based and inclusive.

For each RNA, candidate sites are ordered by mismatch count, transcript identifier and start coordinate, with truncation at the configured site limit. Gene-level summaries are ordered by best mismatch count, then by the numbers of distinct small RNAs and sites, both in descending order. An exact seed is required to nominate a site, so distributing mismatches across the anchors can remove windows even when they satisfy the full-length mismatch ceiling. The reported identity describes sequence agreement under the ungapped model.

The interface exports tab-separated tables for small RNA quality control, candidate sites, historical hypotheses, candidate genes and per-RNA summaries. Historical associations, when supplied, are written to their own table. A JavaScript Object Notation (JSON) manifest records the screening method, analysis counts, scan information and SHA-256 checksums of supplied inputs. Keeping site and gene outputs jointly available allows researchers to trace a gene ranking back to the intervals that contributed to it. The repository includes a synthetic example [9]. With the bundled small-RNA FASTA, transcript FASTA, transcript-to-gene map and expression inputs, the release engine returned one 22-nucleotide site at transcript positions 4–25, with zero mismatches, for RNA_TEST_01 and TX_TEST_001. The run produced the candidate, gene-summary and provenance outputs described above. This example checks the program’s input and output behavior.

### Graph inputs and supervised link reconstruction

The graph autoencoder was trained to reconstruct similarity links between non-coding RNA (ncRNA) nodes from their features and the training graph. The benchmark used 884 nodes and 4,782 edge records from the integrated PRJNA419326 graph [8]. The feature matrix X has 884 rows and 16 columns. Each row concatenates one-hot node-type and RNA-type indicators, log(1 + L)/10 for sequence length L, and a length-validity indicator. The transformed length and its validity indicator are set to zero when length is missing or invalid. These features are constructed independently of the held-out adjacency, and the encoder jointly learns new node embeddings.

The split groups all records for an unordered node pair, including reciprocals, in a single partition [10]. Within strata defined by the predominant edge type for the pair, approximately 10% of pairs are assigned to validation and 10% to test where stratum size permits. The remaining pairs are used for training. The message-passing adjacency is the unweighted, undirected projection of the training edge records and is held fixed for all forward passes. Node identities and intrinsic features are shared across partitions. Consequently, the protocol evaluates transductive reconstruction of held-out links.

A positive example is an unordered pair of ncRNA nodes with at least one experimental_sequence_similarity or experimental_drought_response_similarity relation. Negative examples are sampled from pairs of nodes involved in at least one such relation for which no edge of any type is recorded in the full graph. These labels denote unobserved links for the benchmark. The negative pool for training is three times the size of the training positives. Validation and test use fixed, disjoint negative draws with one negative per positive. The training draw is resampled without replacement within each epoch, with one negative per positive.

### Engineering rationale for the design choices

The engineering decision to separate sequence screening from graph analysis addresses two distinct requirements. Sequence screening must return transcript intervals that can be checked against the underlying sequence. Exact anchors select windows for full-length mismatch counting. This prefilter limits full-length comparisons and makes the search non-exhaustive. The GAE assigns scores to pairs of graph nodes. The separation allows sequence screening to run without loading a trained model. At the platform level, containerized services and input-file checksums associate each run with its inputs and artifacts.

A graph autoencoder is appropriate for the relational structure of the task. Graph convolution combines each node’s intrinsic features with information from its neighbors. Recorded similarity links supply positive labels for the structural benchmark. Two graph convolution layers aggregate information from nodes up to two hops away in the training adjacency. Degree normalization scales neighboring contributions according to node connectivity [8, 11, 12].

The inner product is consistent with an undirected relation because reversing the order of the two RNAs leaves the score unchanged. The decoder reuses the node embeddings and has no trainable parameters. With 16 input features, 64 hidden channels and 16 latent dimensions, the encoder has 2,128 trainable parameters including biases. The graph size allowed all nodes and the sparse training adjacency to be processed in one CPU training pass per epoch. Depth and width define the evaluated configuration. A controlled comparison would be needed to estimate their effects on performance.

Grouping by unordered node pair keeps reciprocal records in one partition. This prevents, for example, the reverse edge of a test pair from entering the message-passing adjacency. Sampling unobserved pairs supplies computational controls for graph reconstruction. Selecting the checkpoint by validation average precision reserves the test set for the final evaluation.

### Graph convolution and training algorithm

The PyTorch Geometric encoder implements two degree-normalized graph convolutions (GCNConv) with learnable biases [8, 11]. Let Â denote the symmetrized training adjacency with missing self-loops added, and let D̂ be its diagonal degree matrix. Define the propagation operator S = D̂^(−1/2) Â D̂^(−1/2). Both layers aggregate features over the same sparse training adjacency. In matrix form, with biases broadcast across nodes, the forward pass is

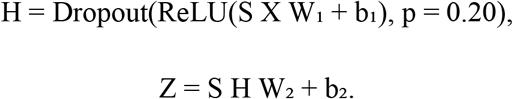

The first weight matrix W₁ maps 16 input features to 64 hidden channels. H has shape 884 × 64. The second weight matrix W₂ maps the hidden representation to Z of shape 884 × 16. Dropout is active only during training. The decoder produces a logit for a node pair (u, v) as s(u, v) = zᵤᵀzᵥ, the inner product between the corresponding rows of Z [12]. The symmetric decoder has no trainable weights. Its sigmoid score is used to rank pairs.

Training minimizes the mean binary cross-entropy over the positive and sampled negative pairs, using logits directly for numerical stability. For a label y in {0, 1} and score s, the per-pair loss is log(1 + exp(s)) − y s. Gradients are computed by backpropagation through the decoder and both convolution layers. The implementation uses full-batch graph propagation on the CPU, Adam with a learning rate of 0.01 and weight decay of 10⁻⁵, and a base seed of 42 for PyTorch, NumPy and Python.

**Algorithm 1.** Full-batch GAE training and held-out evaluation.

1. Load the graph and the grouped split. Build X and the training-only adjacency. Prepare disjoint negative pools and initialize the encoder and Adam.
2. For each epoch from 1 to 200, sample as many training negatives as positives with the epoch-specific seed 42 + epoch.
3. Run both graph convolutions with training dropout, compute the pair logits and the mean loss, backpropagate, and take one Adam update.
4. Disable dropout and recompute embeddings with the training adjacency. Evaluate average precision (AP) on the fixed validation pairs. Save the weights whenever AP improves.
5. Stop after 35 epochs without improvement. Restore the best weights and evaluate the fixed test pairs once, using the area under the receiver operating characteristic curve (ROC-AUC) and AP.

The training procedure saves the selected weights and model dimensions, logs training loss and validation metrics for each epoch, and produces a report with test metrics and SHA-256 checksums of the graph and split inputs.

### Case study inputs and external analyses

The evaluation used public drought stress (DS) and control (CK) libraries from Zhengdan958 maize seedling roots [5]. The three mature queries were zma-miR164e-5p, zma-miR408a and zma-miR528a-5p, selected from the source study. Both predictors used the same 72,539 cDNA sequences from B73 NAM 5.0 [13, 14]. The MaizeSiteTrace run allowed up to three mismatches and reported up to 300 sites per small RNA. The workflows and their evidence sources are shown in Fig. 1.

**Fig. 1.**
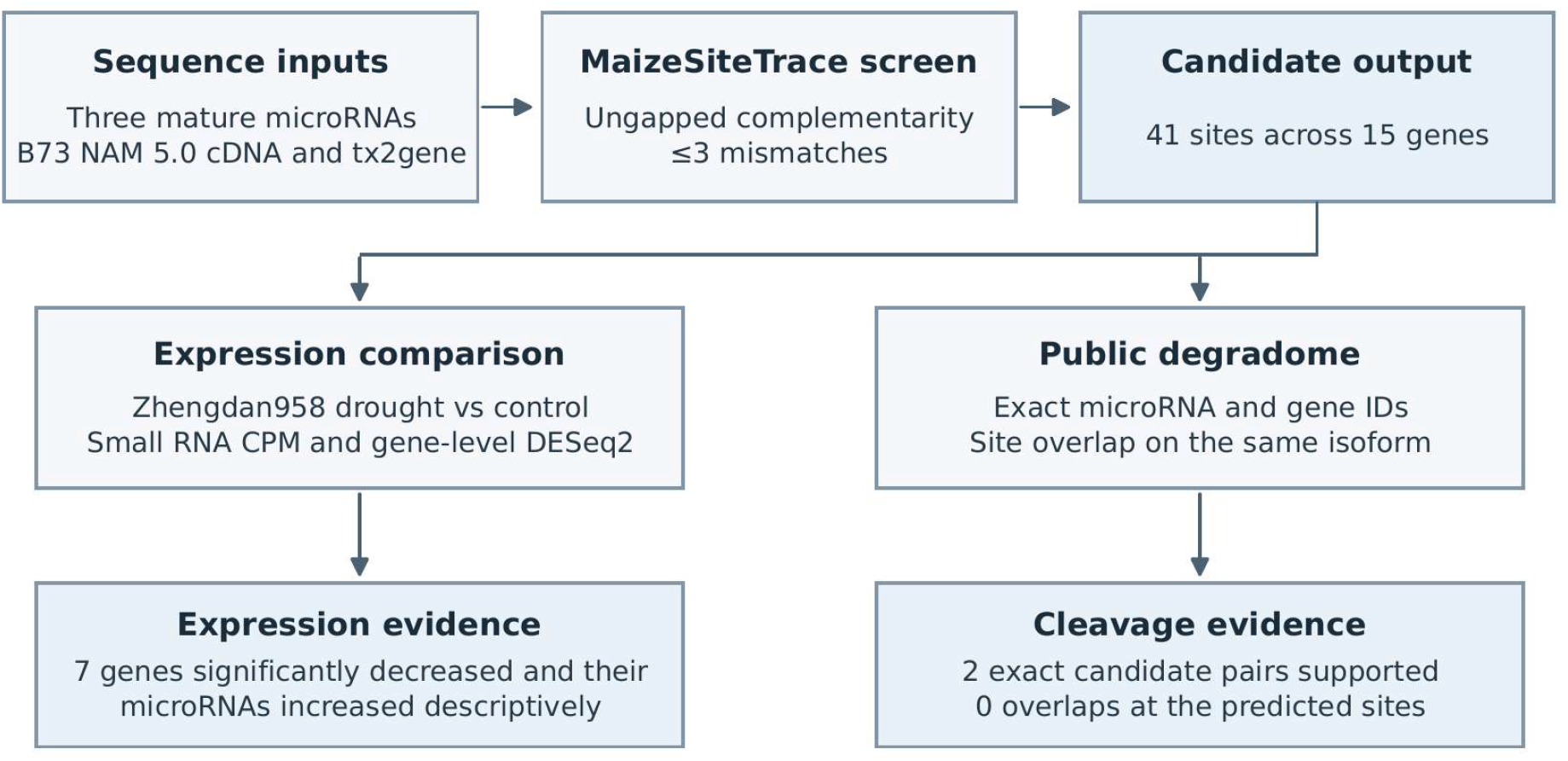
MaizeSiteTrace screening and downstream evidence review. The expression arm compares drought stress and control in Zhengdan958. The public degradome arm checks matched microRNA–gene pairs and evaluates interval overlap on the same isoform. The figure is archived with MaizeSiteTrace V3.3 [15].

### ChatGPT assisted with the code used to draw the figure

TargetFinder v1.7 processed each mature microRNA separately, with the maximum prediction score set to 4 and two threads per query. It used the BioContainers image quay.io/biocontainers/targetfinder:1.7--hdfd78af_4. Transcript identifiers were reduced to B73 gene identifiers by removing the terminal isoform suffix (_T followed by digits). Predictions were deduplicated by mature microRNA and gene identifier. The Jaccard index was computed as the number of shared pairs divided by the number in the union. The directional overlap uses the output of one predictor as the denominator and therefore depends on the selected predictor.

Each condition comprised three single-end small RNA libraries and three paired-end RNA sequencing (RNA-seq) libraries. Small RNA reads of 18–30 nucleotides composed of unambiguous bases were counted by exact match to the mature sequences in Supplementary Table S8 of Yang et al. [5]. Counts per million reads (CPM) used the total number of FASTQ reads as the denominator. For each microRNA, the descriptive log₂ fold change was log₂[(mean CPM in DS + 0.1)/(mean CPM in CK + 0.1)]. Expression results from the two assays were joined at the condition level.

Paired-end reads were quantified with Salmon 1.10.3 against a transcriptome-only B73 NAM 5.0 index with k = 31 and duplicate reference sequences retained [16]. Transcript estimates were aggregated at the gene level with tximport [17] and analyzed with DESeq2 1.50.2 [18]. The DESeq2 analysis retained genes with estimated counts of at least 10 in at least three libraries. The MaizeSiteTrace candidates were joined to the complete DESeq2 results by exact B73 gene identifier. In the external case-study analysis, inverse expression required positive descriptive microRNA log₂ fold change and negative gene log₂ fold change at adjusted P < 0.05. The microRNA ratios are descriptive group summaries. This case-study rule is distinct from the optional expression annotation in the application.

The degradome audit used Supplementary Table S14 of Gandham et al. [19]. The audit accepted exact mature microRNA and gene identifiers with degradome categories 0–2 and reported P ≤ 0.05. For records with a matched isoform, candidate intervals and published cleavage intervals were compared on that isoform. The public degradome libraries provide evidence from maize material distinct from the Zhengdan958 drought contrast.

### Additional validation design for the unchanged V3.3 release

Additional analyses were performed using outputs from the deployed, unchanged MaizeSiteTrace V3.3 target-screening engine. The Zhengdan958 panel (B73 NAM 5.0), the Seeve panel (B73 AGPv3.31), and the miR395-variant experiment use different biological inputs and reference annotations and were therefore treated as separate analyses. The additional GUI runs used a maximum of three mismatches, a minimum sequence entropy of 1.4, a cap of 300 sites per RNA, and disabled historical associations. JSON provenance manifests record parameters, counts and SHA-256 checksums. Predicted intervals are sequence-based hypotheses rather than direct demonstrations of cleavage.

Published PARE cleavage evidence was evaluated at three distinct levels: mature microRNA–gene pair, mature microRNA–transcript pair, and transcript-specific cleavage site determined by the 5′ end of the PARE fragment. Agreement at gene level does not establish an exact match of cleavage coordinates. For the He et al. dataset [24], retrieval of reference sites was evaluated under a fixed budget of ten candidates per RNA.

Cross-study transcriptomic replication was evaluated using three fixed 20-gene lists constructed exclusively from the B73 Seeve data [22]. List A used expression information, list B additionally incorporated degradome evidence, and list C additionally incorporated V3.3 site count, number of associated microRNAs and minimum mismatch count. The lists were then assessed in FR697 at 24 and 48 hours [23] and in four Marcon et al. genotype contrasts at six hours [25]. Confirmation required concordance with the B73 log₂ fold-change direction, FDR ≤ 0.05 and an absolute expression change of at least 1.5-fold. This is a gene-level transcriptomic replication analysis, not validation of direct targeting or prediction of drought-tolerance phenotypes. The ranking comparisons were performed outside the trained graph autoencoder.

## Results

### Candidate sites and predictor agreement

The three-query screen returned 41 sites in 15 genes, corresponding to 15 distinct mature microRNA–gene pairs (Table 1). TargetFinder returned 43 pairs. Eleven pairs were shared, with four restricted to the MaizeSiteTrace output and 32 restricted to the TargetFinder output in this comparison. The intersection represented 73.3% of MaizeSiteTrace pairs and 25.6% of TargetFinder pairs. The union comprised 47 pairs, giving a Jaccard index of 11/47 (23.4%). The comparison was conducted at the pair level after collapsing transcript isoforms.

**Table 1.** Screening results and gene-level expression by mature microRNA.

| **Mature microRNA** | **Descriptive RNA log<sub>2</sub>FC** | **Sites / genes** | **Shared with TargetFinder** | **Gene down** | **Gene up** | **Gene adjusted P ≥ 0.05** |
|---|---|---|---|---|---|---|
| zma-miR164e-5p | +0.785 | 21 / 4 | 3 | 0 | 2 | 2 |
| zma-miR408a | +2.003 | 12 / 7 | 4 | 5 | 1 | 1 |
| zma-miR528a-5p | +3.545 | 8 / 4 | 4 | 2 | 1 | 1 |
| Total | — | 41 / 15 | 11 | 7 | 4 | 4 |

**Gene up and down denote the DS versus CK comparison at gene adjusted P < 0.05. RNA log<sub>2</sub>FC is a descriptive ratio of group-average CPM values.**

**Table 1A.**
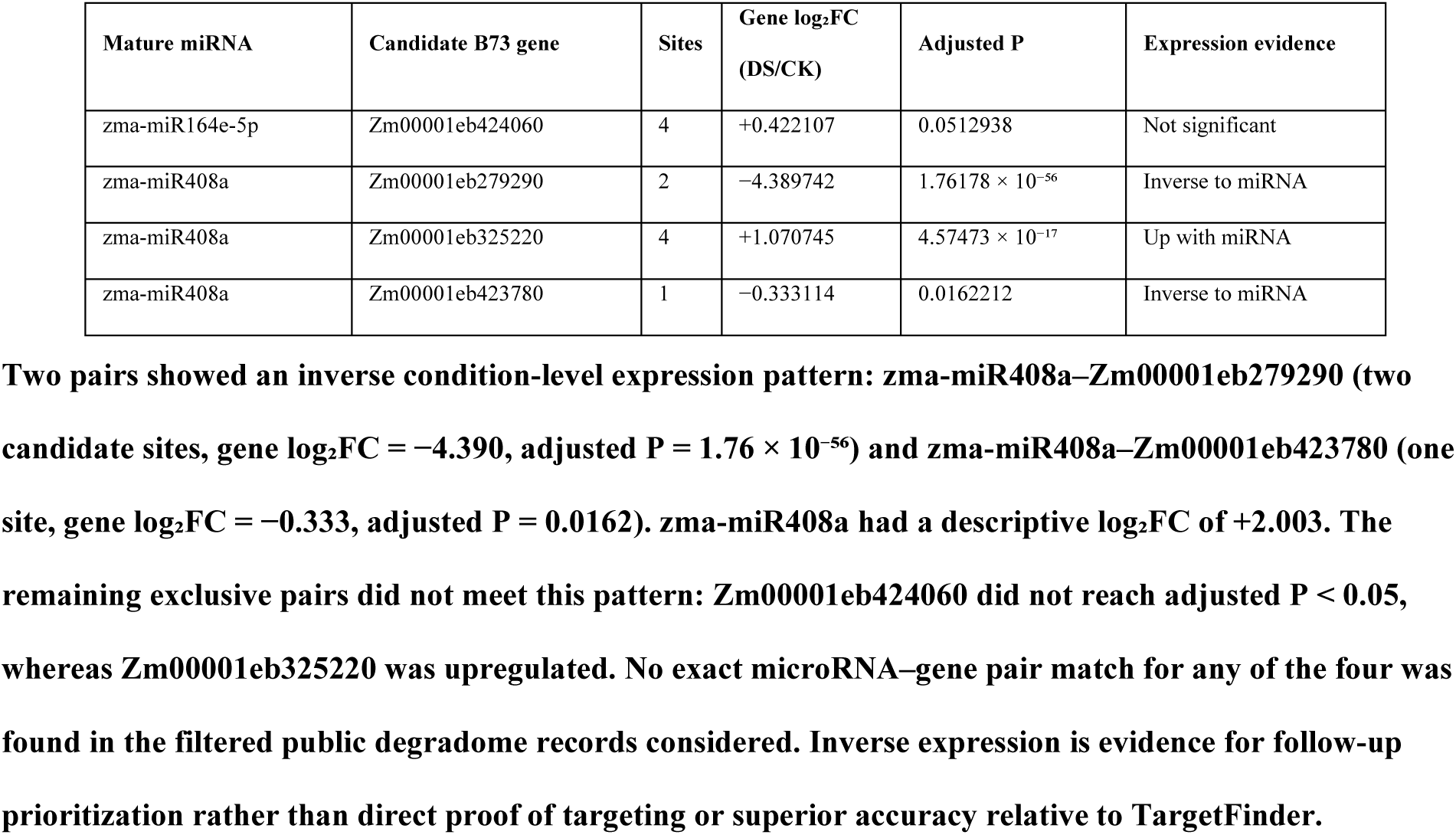
MicroRNA–gene pairs reported only by MaizeSiteTrace V3.3 in the TargetFinder v1.7 comparison.

### Candidate pairs detected exclusively by MaizeSiteTrace

Using the same three mature microRNAs and B73 NAM 5.0 reference, four of the 15 microRNA–gene pairs returned by MaizeSiteTrace were absent from the TargetFinder v1.7 output under the selected thresholds (Table 1A). This is a difference between predicted sets, not evidence that the genes are novel or have never been investigated. Exclusivity is defined for a given microRNA–gene pair; it does not preclude the gene being reported with another microRNA or in another study.

### Expression evidence

Salmon mapping rates across the six RNA-seq libraries ranged from 77.77% to 82.76%. Of the 26,053 genes retained after filtering, 8,078 were called downregulated and 7,750 upregulated at adjusted P < 0.05 in the drought contrast. All 15 candidate genes had DESeq2 results. Seven showed inverse condition-level expression with a corresponding small RNA, including five candidates for zma-miR408a and two for zma-miR528a-5p. TargetFinder also recovered five of these seven pairs.

The largest decreases among the candidate genes were observed for Zm00001eb279290, paired with zma-miR408a (log₂ fold change −4.390, adjusted P = 1.76 × 10⁻⁵⁶), and Zm00001eb194370, paired with zma-miR528a-5p (log₂ fold change −3.698, adjusted P = 1.70 × 10⁻⁷). The group-level changes identify pairs for further review and can reflect independent responses to drought.

### Degradome evidence at the transcript level

The filtered public degradome audit identified category 0 records for zma-miR164e-5p paired with ZmNAC40 (Zm00001eb183190) and ZmNAC30 (Zm00001eb245030). In each matched isoform the published cleavage coordinate fell outside the MaizeSiteTrace interval (Table 2). In the drought contrast ZmNAC40 increased (log₂ fold change +0.770, adjusted P = 4.43 × 10⁻⁴). The ZmNAC30 estimate was −0.241 (adjusted P = 0.531). The seven inverse-expression pairs yielded zero exact pair matches in this filtered public degradome audit.

**Table 2.** Predicted intervals and published cleavage records for the two matched pairs.

| **Gene** | **Isoform** | **MaizeSiteTrace interval** | **Published interval** | **Cleavage position** | **Degradome category** |
|---|---|---|---|---|---|
| ZmNAC40 | T001 | 855–875 | 552–572 | 563 | 0 |
| ZmNAC30 | T002 | 893–913 | 806–826 | 817 | 0 |

**Both pairs involve zma-miR164e-5p. Positions are transcript coordinates on the specified isoform. The published intervals and cleavage evidence are from the filtered public audit [19].**

### Structural graph benchmark

Table 3 reports the partition sizes. Validation AP selected the checkpoint at epoch 87, and early stopping occurred at epoch 122. The evaluation record reports a test ROC-AUC of 0.542509 and AP of 0.554925 for the reconstruction of similarity links [20].

**Table 3.**
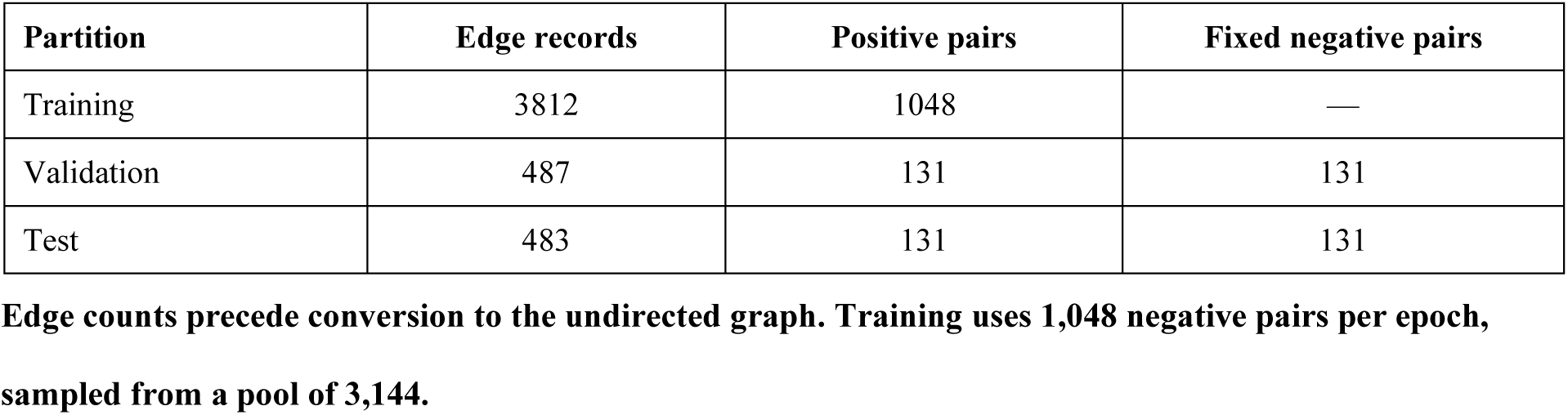
Partitions of the graph reconstruction benchmark.

| **Partition** | **Edge records** | **Positive pairs** | **Fixed negative pairs** |
|---|---|---|---|
| Training | 3812 | 1048 | — |
| Validation | 487 | 131 | 131 |
| Test | 483 | 131 | 131 |

**Edge counts precede conversion to the undirected graph. Training uses 1,048 negative pairs per epoch, sampled from a pool of 3,144.**

**Table 4.** Separate screening runs performed by the original MaizeSiteTrace V3.3 GUI.

| **Panel** | **Eligible RNAs** | **Transcripts** | **Sites** | **Genes** | **Annotation** |
|---|---|---|---|---|---|
| Initial Zhengdan958 | 3 | 72,539 | 41 | 15 | B73 NAM 5.0 |
| Seeve 2019 | 79 | 63,235 | 410 | 189 | B73 AGPv3.31 |
| Zhengdan958 isomiR | 4 | 63,235 | 22 | 10 | B73 AGPv3.31 |

**Table 5.** Gene-expression replication of three B73-defined, fixed 20-candidate lists in independent genotype contrasts.

| **Validation dataset** | **A: expression** | **B: + PARE** | **C: + V3.3** |
|---|---|---|---|
| FR697, 24 h | 16/20 | 15/20 | 15/20 |
| FR697, 48 h | 18/20 | 14/20 | 14/20 |
| Mo17, 6 h | 8/20 | 9/20 | 8/20 |
| B73, 6 h | 13/20 | 14/20 | 13/20 |
| B73 × Mo17, 6 h | 16/20 | 16/20 | 15/20 |
| Mo17 × B73, 6 h | 13/20 | 14/20 | 14/20 |

### Additional real-data checks of the unchanged V3.3 engine

The Seeve 2019 GUI manifest (21 November 2026) documents acceptance of all 79 input microRNAs, a scan of 63,235 AGPv3.31 transcripts, no transcripts lacking gene mapping, and 410 candidate sites across 189 genes. A separate four-small-RNA Zhengdan958 run yielded 22 candidate sites in 10 genes using the same 63,235-transcript reference. These counts derive from the deployed, unchanged V3.3 engine, without any modifications to candidate enumeration.

In the Zhengdan958 panel, the interface maintained separate 21-nt and 20-nt miR395 records for transcript GRMZM2G042171_T01 (SULTR2.1): intervals 305–325 and 305–324, respectively, with two and one mismatches. The corresponding expected PARE 5′ positions are 316 and 315. A prior exploratory audit of pooled Zhengdan958 degradome reads reported zero and one exact 5′ reads at these coordinates, respectively. One read in a pooled library without condition-resolved biological replication does not establish cleavage or its dependence on water deficit. The case illustrates auditable separation of related sequence hypotheses rather than biological predictive accuracy.

### External PARE panels and cross-study gene-response replication

In the published maize PARE panel of He et al. [24], MaizeSiteTrace V3.3 recovered 5 of 40 reference cleavage sites among the ten highest-ranked candidates per RNA (5/40). This figure describes reference-site retrieval at a fixed candidate budget. It is not an estimate of global biological sensitivity or of the precision of candidate interactions.

Adding V3.3 site-derived attributes to the B73 gene lists did not yield a systematic improvement in external transcriptomic replication. In FR697 at 24 hours, 16, 15 and 15 of the 20 candidate genes met the replication criteria for lists A, B and C, respectively; at 48 hours the counts were 18, 14 and 14. The four six-hour genotype contrasts in the Marcon study likewise showed no consistent benefit for list C. The denominator remained fixed at 20 when a gene did not pass the external expression filter, retaining the originally specified candidate budget.

## Discussion

The practical contribution of MaizeSiteTrace is the joint reporting of candidate intervals, transcript-to-gene mappings, expression context and input provenance. TargetFinder also provides transcript alignments and coordinates. The contribution demonstrated here is a workflow that retains these details as individually inspectable outputs alongside the gene-level shortlist. A researcher can take a specific site from the candidate table into a downstream cleavage-evidence review and record whether the same isoform and interval are involved.

The four pairs absent from the TargetFinder output represent the clearest complementary contribution of the V3.3 comparison. Two display an inverse gene-versus-microRNA response under drought, including the markedly downregulated Zm00001eb279290. This yields additional hypotheses for site-level degradome evidence, 5′ RLM-RACE, reporter assays, or functional experiments. The result does not establish the discovery of novel genes or confirmed causal regulation: the added value is an auditable shortlist of distinct, experimentally testable candidates.

The two matched NAC pairs illustrate this workflow. A gene-level lookup alone would return two records that support the corresponding microRNA–gene pairs. Comparing coordinates on the matched isoforms shows that the published cleavage signals map to different intervals. Similarly, opposite changes in the two assays identify candidates on expression grounds, but group-level measurements can reflect a common response to water stress. The filtered public degradome audit and the condition-level expression comparison therefore provide distinct types of evidence useful for planning follow-up.

The TargetFinder comparison describes output agreement on a common reference and a small panel of mature microRNAs selected from the source study. The tools apply different search and scoring rules, including position-dependent penalties in TargetFinder and an unweighted mismatch ceiling in MaizeSiteTrace. The Jaccard value quantifies agreement of the reported pair sets. Estimating sensitivity, precision or site-localization performance would require independently labeled sites and an explicitly defined evaluation design. The study did not quantify site-level agreement between predictors or measure comparative runtime and memory.

Using B73 NAM 5.0 supplies consistent transcript and gene identifiers for the comparison. Differences between B73 and Zhengdan958 in transcript sequence or isoform use could affect quantification and target recovery. The sequence screen uses an ungapped model and provides no binding energy or target-accessibility estimate. The expression comparison joins condition-level assays, and the public degradome records derive from a different biological context. These choices define the scope of inference in the current case study. Context-matched cleavage data and a larger independently annotated target panel would support a broader assessment.

In the structural graph benchmark, the ROC-AUC and AP were close to their chance-level reference values of 0.5 on the balanced test set, indicating limited discrimination for the similarity labels used. The observation applies to held-out pairs among the same nodes. Generalization to new nodes and prediction of experimentally supported microRNA targets would require task-specific labels and evaluation partitions.

The additional experiments sharpen the engineering distinction between site-level auditability and target-recovery performance. The former is supported by the separate miR395-variant outputs, consistent transcript coordinates and complete provenance manifests; the latter requires independent, position-resolved cleavage evidence and a harmonized evaluation protocol. A predicted site is a computational hypothesis. Opposite expression direction, membership of a common gene in a PARE dataset, and one matching 5′ degradome fragment are not interchangeable forms of biological validation.

The FR697/Marcon analyses provide a useful negative control: adding site features from the deployed V3.3 engine did not increase top-20 transcriptomic replication consistently across the examined contrasts. This does not negate the use of the software for individual site inspection, but it prevents a claim of a general increase in predictive accuracy for drought-response genes based on these results. Cross-study comparison is constrained by genotype, sampled root region, stress duration and modality, and the lack of functional verification of the nominated target sites.

## Conclusions

Compared with TargetFinder, MaizeSiteTrace V3.3 identified four exclusive microRNA–gene pairs, including two with inverse gene-versus-microRNA expression under drought; these are candidates for follow-up rather than validated interactions. MaizeSiteTrace V3.3 provides an engineering workflow that links mature small-RNA sequence, transcript interval, gene identity, expression evidence and computational provenance. Additional analyses of the unchanged deployed software recorded 410 sites across 189 genes for 79 Seeve microRNAs and distinguished two miR395 variants with adjacent candidate cleavage positions. Fixed top-20 lists tested in independent genotypes did not show a systematic increase in transcriptional replication when V3.3 site descriptors were added. These findings support its role in candidate inspection, provenance reporting and planning of experimental follow-up; they do not establish superior global sensitivity, experimentally verified cleavage for the newly proposed sites, or prediction of whole-plant drought tolerance.

### Availability and requirements

### Project name

MaizeSiteTrace V3.3.

#### Project home page and archive

The public source and Windows distribution are accessible from the v3.3 GitHub release [6]. The versioned software and documentation are archived on Zenodo [15].

#### Operating system, language and requirements

The Windows x64 distribution runs Linux containers with Docker Desktop and Docker Compose. The application uses Python and Streamlit, with FastAPI for the main interface service. The structural benchmark uses PyTorch, PyTorch Geometric and scikit-learn [8]. The transcriptomic reanalysis uses R, tximport and DESeq2.

#### License and restrictions

MaizeSiteTrace V3.3 Software Use Only License [6]. Anyone who lawfully obtains the software may download, install and run it for their own use without a royalty. Prior written permission is required for modification, redistribution, republication, sale of copies, and sublicensing, subject to applicable law. Third-party components and datasets retain their respective terms.

## List of abbreviations

CK: control condition
CPM: counts per million reads
DS: drought stress
FC: fold change
JSON: JavaScript Object Notation
NAM: nested association mapping
PARE: parallel analysis of RNA ends
RNA-seq: RNA sequencing
SHA-256: Secure Hash Algorithm 256-bit
TSV: tab-separated values
AP: average precision
GAE: graph autoencoder
GCN: graph convolutional network
ncRNA: non-coding RNA
ROC-AUC: area under the receiver operating characteristic curve.

## Declarations

### Ethics approval and consent to participate

Not applicable. The study reanalyzed publicly available plant sequencing data.

### Consent for publication

Not applicable.

### Availability of data and materials

Raw reads are available in the NCBI Sequence Read Archive as individual run accessions listed in Table 6. Mature sequences are documented in Supplementary Table S8 of Yang et al. [5]. Public degradome records are available in Supplementary Table S14 of Gandham et al. [19]. The B73 NAM 5.0 reference is available through Ensembl Plants [14]. Additional file 1 contains the 15 mature microRNA–gene pairs with site counts, TargetFinder membership, expression statistics and exact-pair membership in the filtered degradome audit. The software version and documentation are archived in Zenodo [15]. The example input files, the partitioning and training implementations, and the evaluation report generator are available in the v3.3 repository [8, 9, 10, 20]. Repeating the historical GAE run requires the integrated node and edge tables and the grouped split described by those scripts. The training code is in step_46_train_safe_gae_v33.py. The additional unchanged-V3.3 runs are documented by SHA-256 manifests for the Seeve2019 and Zhengdan958_isomiR panels.

**Table 6.** Public sequencing runs used in the expression reanalysis.

| **Assay** | **Control CK** | **Drought stress DS** |
|---|---|---|
| RNA-seq | SRR26277101, SRR26277105, SRR26277106 | SRR26277098, SRR26277099, SRR26277100 |
| Small RNA | SRR26277095, SRR26277096, SRR26277097 | SRR26277094, SRR26277103, SRR26277104 |

**Run accessions are resolvable at the NCBI Sequence Read Archive [21].**

### Authors’ contributions

LC designed and implemented the software, designed the case study, developed the computational workflow, performed the analyses and is responsible for the interpretation and final manuscript.

## Supporting information

Additional File 1 - Candidate-pair evidence table

## Acknowledgements

The author acknowledges the research groups that made the primary sequencing data and supplementary materials publicly available [5, 19].

## Use of generative AI

ChatGPT (OpenAI, GPT-6, November 2026) assisted with drafting, English-language revision and presentation of the engineering description from existing project materials and source code.

ChatGPT also assisted with code for the workflow figure and the TargetFinder comparison table. The author is responsible for verifying the source material, software description, results, references and final manuscript.

## Additional file

**Additional file 1**. Candidate-pair evidence table (CSV). Each row reports one mature microRNA–gene pair, the MaizeSiteTrace site count, TargetFinder membership, descriptive microRNA log₂ fold change, DESeq2 gene log₂ fold change and adjusted P value, gene-expression direction and exact-pair status in the filtered public degradome audit.

